# Temporal gating of neurogenesis by a fetal circadian clock

**DOI:** 10.64898/2026.12.09.772552

**Authors:** Lingyan Fang, Takaaki Kuniya, Sara Kukimoto, Hiroki Sugishita, Tomohiro Matsuda, Tsuyoshi Hirota, Megumi Hatori, Yukiko Gotoh

## Abstract

Early-stage embryos lack a functional circadian clock, and whether circadian rhythms emerge in the developing brain to regulate neurodevelopment remains unknown. Here we show that a functional circadian clock is established during late embryonic stages in the mouse neocortex. *In vivo* time-series RNA sequencing reveals genome-wide ∼24-h transcriptional rhythms in progenitor cells, partitioned into two antiphasic programs, with the daytime-phased gene module enriched for neuronal differentiation. Consistent with these oscillatory transcriptional dynamics, the core clock transcription factor BMAL1 exhibits diurnal chromatin binding, and neurogenesis is enhanced during the daytime at late embryonic stages. Genetic disruption of the fetal circadian clock impairs neuronal differentiation and reduces the production of layer 2/3 neurons. Likewise, maternal circadian disruption during gestation leads to aberrant cortical development in the offspring. These findings establish the circadian clock as a developmental oscillator in the fetal neocortex that temporally gates neurogenesis and is required for proper cortical development.

## Introduction

Long before birth, the fetus develops within the daily rhythms of its mother. In mature animals, the circadian clock aligns physiology and behavior with the 24-hour light-dark cycle^1,2^; however, its developmental origins remain poorly understood. Mammalian zygotes, early embryos, and differentiating germline cells lack overt circadian oscillations^3–6^, leading to the long-standing view that circadian clocks are dispensable for embryogenesis.

Recent studies have challenged this notion by demonstrating that circadian clocks emerge *in vivo* in the mouse fetal heart and kidney by late gestation^7,8^. These findings raise two important questions: whether circadian clocks are present in other developing tissues, and, more importantly, whether organogenesis is temporally structured across the day. The developing brain remains largely unexplored within this framework. Although circadian oscillations have been detected *ex vivo* in the fetal suprachiasmatic nucleus (SCN)^9–11^, evidence for *in vivo* circadian rhythms during brain development outside the SCN is still lacking.

The neocortex is a highly organized brain structure that undergoes prolonged and tightly regulated development during gestation. Excitatory neurons are generated from radial glial progenitors in the ventricular zone, either directly or via intermediate progenitors (collectively referred to as progenitor cells), and subsequently migrate radially to form the cortical plate^12–16^. Neurons are produced in an inside-out sequence: early-born neurons occupy the deep layers, whereas later-born neurons populate the superficial layers, eventually giving rise to the six-layered cortex^17–19^. Although the developmental stage of a progenitor is known to shape its output over the course of days^20–24^, whether a shorter, daily timescale also contributes to progenitor fate has not been examined.

Here, we investigate whether circadian rhythms are present in the fetal neocortex and whether corticogenesis is temporally regulated by circadian time.

## Results

### Emergence of circadian clock oscillations in the fetal neocortex

Circadian rhythms are generated by cell-autonomous transcriptional–translational feedback loops, in which the BMAL1:CLOCK complex drives rhythmic gene expression that is subsequently inhibited by its own targets, including Period (PER) and Cryptochrome (CRY). The abundance of core clock gene transcripts has recently been shown to increase in the fetal mouse brain toward the end of gestation^25^. However, these measurements were made in whole tissue, leaving unresolved which cells account for this increase and whether clock gene expression oscillates across the day. We first examined the expression patterns of the core clock genes using RNAscope *in situ* hybridization. At embryonic day (E)13, when progenitor cells generate deep-layer neurons, both *Bmal1* and *Per2* were expressed at low levels, with signals detected only in scattered cells across the neocortex (Extended Data Fig. 1a). By E16, when progenitor cells generate superficial-layer neurons, both *Bmal1* and *Per2* were expressed throughout the neocortex, with notably high intensity in the ventricular and subventricular zones (VZ/SVZ) and the cortical plate (CP), and this expression pattern was maintained at postnatal day (P)0 (Extended Data Fig. 1a). To further characterize developmental changes in clock gene expression, we analyzed public single-cell RNA-sequencing data^26^ for multiple core clock genes, including *Bmal1*, *Clock*, *Per2*, and the transcriptional repressor *Nr1d2*. We found that the expression levels of these genes progressively increase as cortical development proceeds, in particular in progenitor cells (Extended Data Fig. 1b). To test whether this transcriptional upregulation is accompanied by the development of circadian oscillations, we monitored the real-time dynamics of PER2 expression using PER2::LUC reporter mice^27^ (Fig. 1a). Cells isolated from the E9 forebrain failed to display discernible bioluminescence oscillations, whereas cells from the E16 neocortex exhibited robust circadian rhythms (Fig. 1b). These observations suggest that the capacity to generate circadian oscillations is acquired during mid- to late-gestation in the developing neocortex. Given that both clock gene expression and oscillatory activity become robust at these later stages, we focused our subsequent analyses on late embryonic stages.

**Fig. 1.**
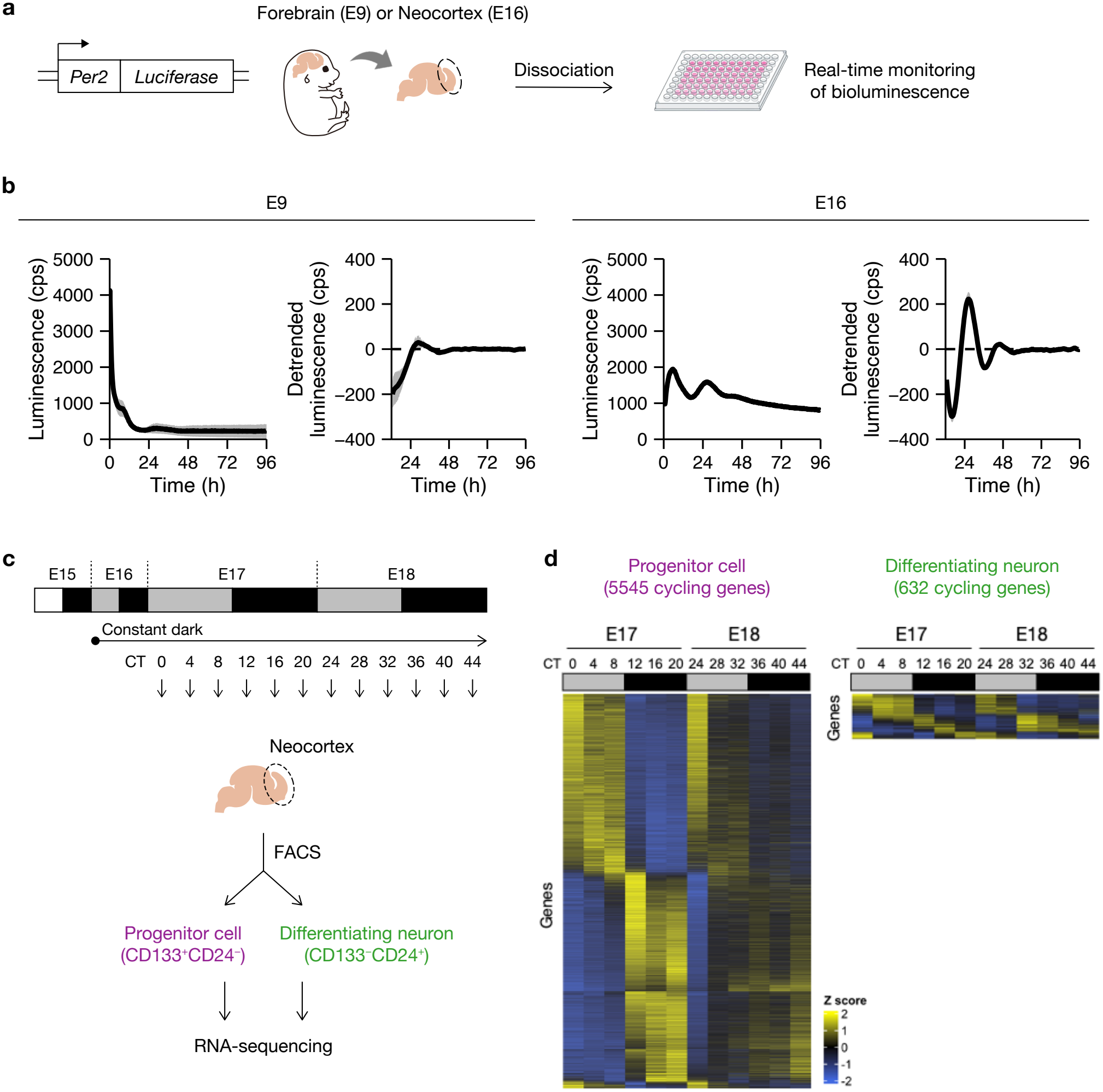
Cortical progenitors acquire circadian rhythms in late gestation. **a**, Schematic of the bioluminescence assay. Cells were dissociated from the forebrain at embryonic day (E)9 or from the neocortex at E16 of PER2::LUC knock-in embryos, and bioluminescence was monitored in real time. **b**, PER2::LUC bioluminescence of E9 forebrain cells (left) and E16 neocortical cells (right). For each stage, raw (left) and detrended (right; 24-h moving average subtracted) traces are shown; time 0 marks the start of recording. Lines and shading represent mean ± s.e.m.; *n* = 3 litters (E9) and 9 embryos (E16). **c**, Design of the time-series RNA sequencing. Pregnant mice entrained to a 12-h light:12-h dark cycle were transferred to constant darkness from the evening of E15. Neocortices were collected every 4 h from CT0 (E17) to CT44 (E18), and progenitor cells (CD133⁺CD24⁻) and differentiating neurons (CD133⁻CD24⁺) were isolated by fluorescence-activated cell sorting (FACS) and subjected to RNA sequencing. CT, circadian time. **d**, Heatmaps of cycling genes in progenitor cells (5,545 genes) and differentiating neurons (632 genes) identified with MetaCycle (Benjamini–Hochberg-adjusted *q* < 0.01, relative amplitude > 0.1). Expression was averaged for each time point and z-scored for each gene, and genes were ordered by peak phase. In **c** and **d**, white and black bars denote the light and dark phases, and gray and black bars in constant darkness denote subjective day and subjective night, respectively. *n* = 3–4 embryos per time point for each population (43 progenitor and 46 neuron samples in total).

We next asked whether these circadian oscillations are also present *in vivo* in the developing neocortex. To address this, we performed time-series RNA-sequencing under constant darkness, minimizing external light cues. Pregnant mice were entrained under a 12-h:12-h light-dark cycle and transferred to constant darkness from the evening of E15. Cortical cells were collected every 4 hours from E17 to E18. To resolve cell-type-specific dynamics, we isolated progenitor cells (CD133^+^CD24^−^) and differentiating neurons (CD133^−^CD24^+^) (Fig. 1c). Consistent with the presence of functional oscillators, we found that progenitor cells exhibited rhythmic expression of core clock genes, including *Bmal1*, *Cry1*, *Nr1d1*, *Nr1d2*, and *Per3* (MetaCycle *q* < 0.01). *Bmal1* and *Nr1d1* oscillated in antiphase, supporting the existence of an operational molecular clock *in vivo* (Extended Data Fig. 2a). In contrast, these rhythms were markedly attenuated in differentiating neurons, where core clock gene expression showed reduced amplitude or weak oscillations (Extended Data Fig. 2a).

To test whether the clock gene rhythms in progenitor cells reflect transcriptional activity of the molecular clock, we performed CUT&RUN for BMAL1 on this population isolated from the E15–16 neocortex at 4-hour intervals (Extended Data Fig. 3a). BMAL1 occupancy at canonical clock target loci, including *Per1*, *Per2*, *Cry1*, *Dbp*, and *Tef*, fluctuated across the day (Extended Data Fig. 3b). These results indicate that BMAL1 binds its target loci in a time-of-day-dependent manner in cortical progenitors *in vivo*, suggesting that the transcriptional–translational feedback loop of the circadian clock is operational in these cells.

Strikingly, rhythmic gene expression in progenitor cells extended beyond clock components. Genome-wide screen for cycling genes identified 5,545 rhythmically expressed transcripts in progenitor cells, corresponding to approximately 42% of the expressed genes (MetaCycle; *q* < 0.01, rAMP > 0.1) (Fig. 1d, Extended Data Fig. 2b). In contrast, only 632 genes (∼5%) were detected as cycling in differentiating neurons (Fig. 1d, Extended Data Fig. 2b). Together, these results reveal that circadian oscillations are extensive in cortical progenitor cells but attenuated upon neuronal differentiation, leading us to focus subsequent analyses on the progenitor population.

### Distinct gene expression signatures between day and night

Which genes are rhythmically expressed in progenitor cells? The peak phases of cycling genes were not uniformly distributed but were concentrated in two windows, CT1–4 and CT13–16 (Fig. 2a). Consistent with this bimodal distribution, unsupervised hierarchical clustering separated the cycling genes into two clusters with opposite temporal profiles: cluster 1 genes (*n* = 2,619) were highly expressed during the subjective day (CT0–8) and low during the subjective night, whereas cluster 2 genes (*n* = 2,926) showed the reverse pattern, peaking during the subjective night (CT12–20) (Fig. 2b, c). We therefore refer to cluster 1 and cluster 2 genes as “day genes” and “night genes”, respectively. Gene ontology (GO) enrichment analysis for each cluster of genes showed that “day genes” were predominantly enriched with genes related to neuronal differentiation (e.g., *Neurod1*, *Neurod2*, *Neurod6*, and *Dcx*), while “night genes” were highly enriched with genes associated with the cell cycle (e.g., *Ccna2*, *Ccnb1*, *Ccnd2*, and *Cdk1*) (Fig. 2d–g). The night-gene module also contained genes that maintain the progenitor state, including *Pax6*, *Sox2*, *Notch1* and *Hes5* (Extended Data Fig. 2c). Overall, these results indicate that progenitor cells exhibit oscillatory expression of functionally distinct gene sets, implying time-of-day dependent changes in transcriptomic dynamics.

**Fig. 2.**
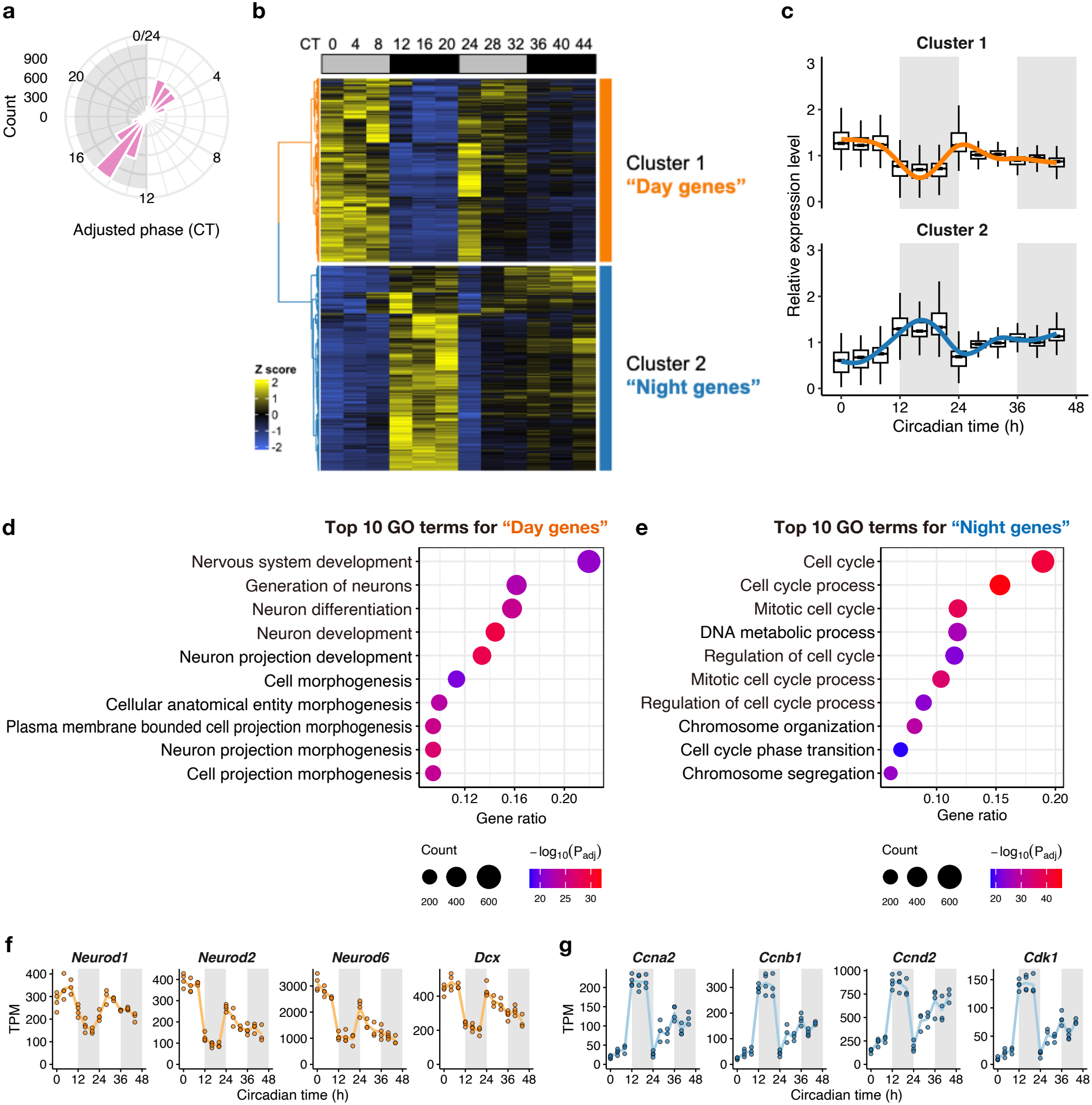
Neurogenic and cell-cycle genes peak in antiphase in cortical progenitors. **a**, Circular histogram of the peak phases of the 5,545 cycling genes in progenitor cells (1-h bins). Peak phases estimated by MetaCycle were normalized to a 24-h period. **b**, Heatmap of the cycling genes in progenitor cells, separated by hierarchical clustering (Euclidean distance, Ward’s method) into cluster 1 (“day genes”, *n* = 2,619) and cluster 2 (“night genes”, *n* = 2,926). Expression was averaged for each time point and z-scored for each gene. **c**, Relative expression of day genes (top) and night genes (bottom) at each time point, normalized to the mean expression of each gene across all time points. Boxes show the median and interquartile range, whiskers extend to 1.5 × the interquartile range, and lines show generalized additive model fits. **d**, **e**, Top ten GO biological process terms enriched among day genes (**d**) and night genes (**e**), analyzed with g:Profiler using the 13,085 expressed genes as background. The ten terms with the highest gene ratio among the 15 most significant terms are shown. Dot size indicates the number of cluster genes in each term, and color indicates −log_10_ of the *P* value adjusted with the g:SCS method. Gene ratio, fraction of annotated cluster genes in each term. **f**, **g**, Expression of representative day genes related to neuronal differentiation (**f**; *Neurod1*, *Neurod2*, *Neurod6* and *Dcx*) and night genes related to the cell cycle (**g**; *Ccna2*, *Ccnb1*, *Ccnd2* and *Cdk1*). Dots, individual embryos; lines, mean of each time point. In **a**, **c**, **f** and **g**, gray shading denotes subjective night; in **b**, gray and black bars denote subjective day and subjective night, respectively. Data are from the progenitor time-series RNA sequencing in Fig. 1c,d; *n* = 3–4 embryos per time point (43 samples in total). CT, circadian time; GO, gene ontology; TPM, transcripts per million.

### Diurnal fluctuations in neuronal differentiation

The enrichment of neuronal differentiation genes in the daytime module prompted us to ask whether neuronal differentiation itself varies across the day. To address this, we co-electroporated progenitor cells *in utero* at E15 and E16 with two plasmids: a differentiation reporter expressing mScarlet3 under the *Neurod1* promoter, and a constitutively expressed EGFP plasmid to label all electroporated cells. Electroporation was performed at either ZT0 or ZT12, and the cortex was analyzed 12 h later (Fig. 3a). Among EGFP⁺ cells, the fraction of mScarlet3⁺ cells was significantly higher during ZT0–12 (daytime) than during ZT12–24 (nighttime) (Fig. 3b, c). To validate this finding using an independent labeling strategy, we labeled progenitor cells with FlashTag (FT) at E15 and E16 at either ZT0 or ZT12, thereby marking a synchronous cohort of progenitors dividing at the ventricular surface, and analyzed the cortex 10 h later (Fig. 3d). Among FT⁺ cells, the fraction of NeuroD1⁺ cells was significantly higher during ZT0–10 (daytime) than during ZT12–22 (nighttime) (Fig. 3e, f). Together, these results indicate that neuronal differentiation varies with time of day, with a greater fraction of progenitors initiating neuronal differentiation during the daytime.

**Fig. 3.**
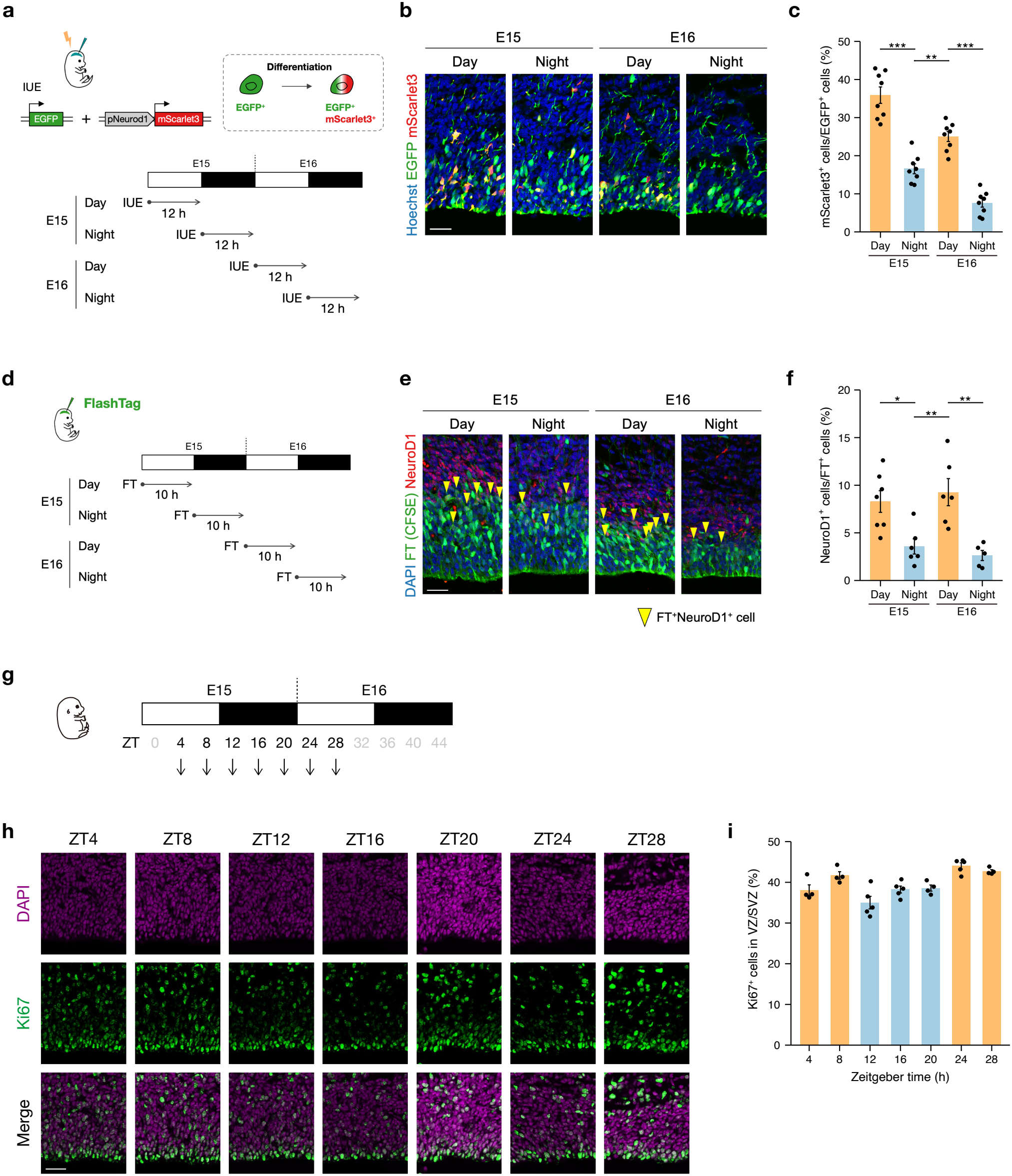
Cortical progenitors initiate neuronal differentiation preferentially during the day. **a**, Design of the *Neurod1* reporter assay. A plasmid expressing mScarlet3 under the *Neurod1* promoter (pNeurod1-mScarlet3) was co-electroporated *in utero* with a constitutive EGFP plasmid at ZT0 (day) or ZT12 (night) on E15 or E16, and brains were analyzed 12 h later. Cells that initiate neuronal differentiation become EGFP⁺mScarlet3⁺. **b**, Representative images of electroporated neocortex showing EGFP (green), mScarlet3 (red) and Hoechst (blue). **c**, Percentage of mScarlet3⁺ cells among EGFP⁺ cells; *n* = 8 embryos per group. **d**, Design of FlashTag (FT) labeling. CFSE was injected into the lateral ventricle at ZT0 (day) or ZT12 (night) on E15 or E16 to label progenitors dividing at the ventricular surface, and brains were analyzed 10 h later. **e**, Representative images showing FT (CFSE, green), NeuroD1 (red) and DAPI (blue). Yellow arrowheads indicate FT⁺NeuroD1⁺ cells. **f**, Percentage of NeuroD1⁺ cells among FT⁺ cells; *n* = 7 (E15 day), 6 (E15 night), 6 (E16 day) and 5 (E16 night) embryos. **g**, Sampling schedule for Ki67 immunostaining. Embryos were collected every 4 h from ZT4 to ZT28 over E15 and E16. **h**, Representative images of Ki67 (green) and DAPI (magenta) in the VZ/SVZ at each time point. **i**, Percentage of Ki67⁺ cells among DAPI⁺ cells in a 150 µm × 150 µm field of the VZ/SVZ; *n* = 4–5 embryos per time point. In **a**, **d** and **g**, white and black bars denote the light and dark phases. In **c**, **f** and **i**, orange and blue bars denote day and night, respectively; bars show mean ± s.e.m. and dots show individual embryos. One-way ANOVA followed by Tukey’s multiple-comparison test (**c**, **f**); \**P* < 0.05, \*\**P* < 0.01, \*\*\**P* < 0.001. Scale bars, 30 µm. ZT, zeitgeber time; VZ, ventricular zone; SVZ, subventricular zone.

Because the night gene module was enriched for cell-cycle genes, we next asked whether progenitor proliferation also fluctuates across the day. We quantified Ki67⁺ proliferating cells in the VZ/SVZ every 4 h from ZT4 to ZT28 at E15–16 (Fig. 3g, h). The proportion of Ki67⁺ cells varied only modestly across the day, with a low relative amplitude (MetaCycle P = 1.3 × 10⁻³, rAMP = 0.065; Fig. 3i). Thus, unlike neuronal differentiation, progenitor proliferation did not exhibit a robust daily rhythm.

### Dysfunction of the circadian clock impairs neuronal differentiation and reduces the production of layer 2/3 neurons

To investigate the functional role of the circadian clock in neuronal differentiation, we disrupted core clock components in the embryonic neocortex by *in utero* electroporation at E15. Knockdown of either *Bmal1*, *Clock*, or *Nr1d2* increased the fraction of SOX2⁺ progenitor cells and decreased that of DCX⁺ differentiating neurons at E17 (Fig. 4a–c). In contrast, the proportion of Ki67⁺ proliferating cells among SOX2⁺ progenitors was not significantly altered (Fig. 4a–c). Overexpression of BMAL1 together with CLOCK, which also disrupts circadian oscillations, similarly reduced the fraction of DCX⁺ differentiating neurons (Fig. 4d, e). These results suggest that circadian clock disruption impairs differentiation without markedly affecting proliferation. To examine the transcriptional consequences of clock disruption, we performed time-series RNA-sequencing of progenitor cells following BMAL1+CLOCK overexpression (Extended Data Fig. 4a). Rhythmicity analysis identified 2,202 cycling genes in control cells (MetaCycle *P* < 0.05, uncorrected), and these oscillations were broadly dampened upon BMAL1+CLOCK overexpression (Extended Data Fig. 4b, c). Together, these results demonstrate that an intact circadian clock is required for proper neuronal differentiation.

**Fig. 4.**
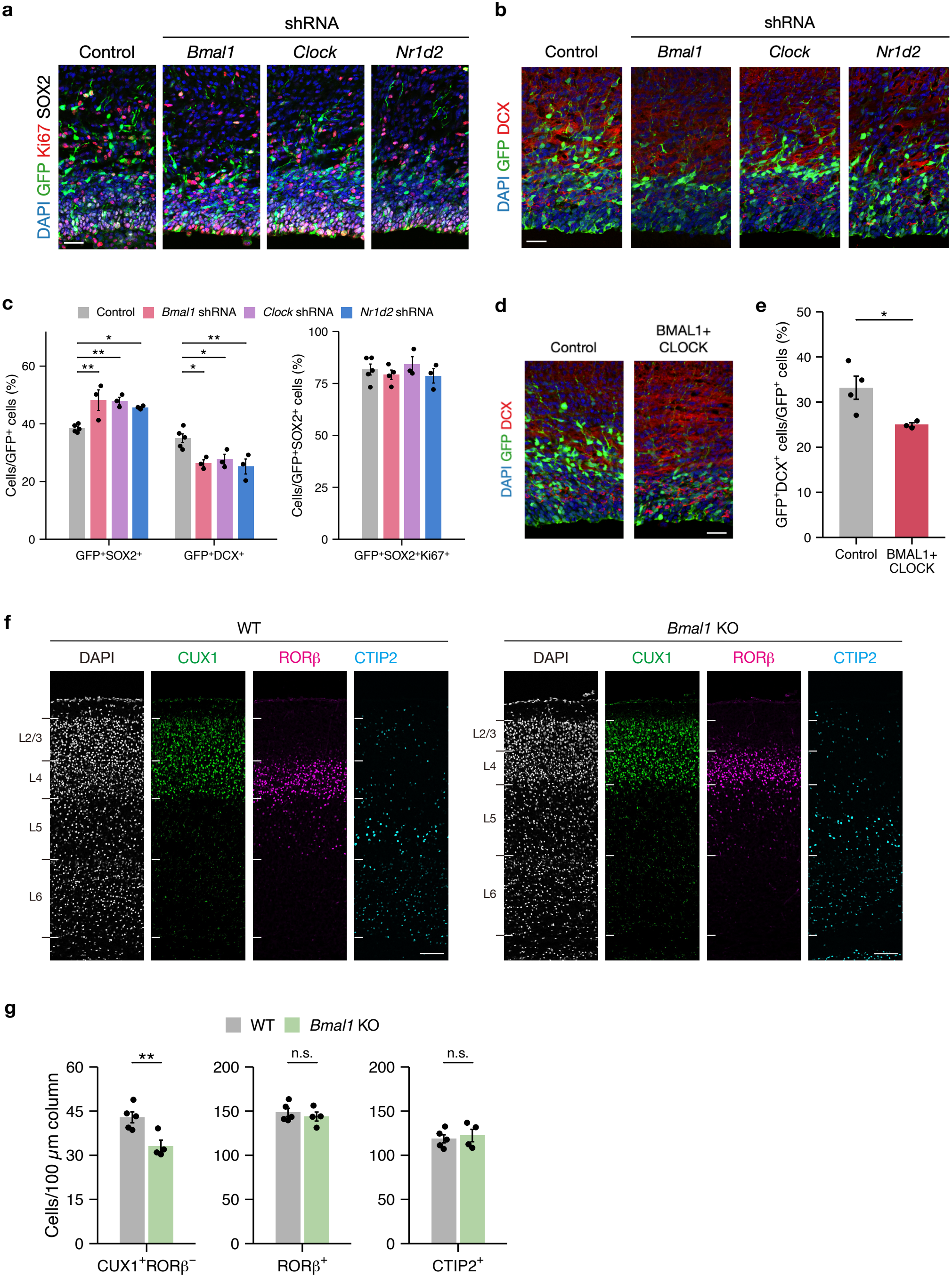
Fetal clock disruption impairs neuronal differentiation and reduces layer 2/3 neurons. **a**, **b**, Representative images of the E17 neocortex electroporated at E15 with pCAGEN-EGFP together with control, *Bmal1*, *Clock* or *Nr1d2* shRNA, stained for Ki67 (red) and SOX2 (gray) (**a**) or DCX (red) (**b**), with GFP (green) and DAPI (blue). **c**, Percentages of SOX2⁺ and DCX⁺ cells among GFP⁺ cells (left) and of Ki67⁺ cells among GFP⁺SOX2⁺ cells (right); *n* = 5 (control) and 3 (each shRNA) embryos for SOX2 and DCX, and 5, 4, 3 and 3 embryos for Ki67. **d**, Representative images of the E17 neocortex electroporated at E15 with pCAGEN-EGFP together with either an empty pCAGEN vector (control) or pCAGEN-Bmal1 and pCAGEN-Clock (BMAL1+CLOCK), stained for DCX (red), with GFP (green) and DAPI (blue). **e**, Percentage of DCX⁺ cells among GFP⁺ cells; *n* = 4 (control) and 3 (BMAL1+CLOCK) embryos. **f**, Representative coronal sections of the barrel field of the primary somatosensory cortex (S1BF) of wild-type (WT) and *Bmal1* knockout (KO) mice at postnatal day 5 (P5), stained for CUX1 (green), RORβ (magenta), CTIP2 (cyan) and DAPI (gray). Ticks mark the layer boundaries. **g**, Numbers of CUX1⁺RORβ⁻, RORβ⁺ and CTIP2⁺ cells over layers 2–6, per 100-µm-wide cortical column. *n* = 5 (WT) and 4 (*Bmal1* KO) mice. Bars show mean ± s.e.m., and dots show individual animals. One-way ANOVA followed by Dunnett’s multiple-comparison test against control (**c**), Welch’s t-test (**e**) and two-tailed Student’s t-test (**g**); \**P* < 0.05, \*\**P* < 0.01, \*\*\**P* < 0.001; n.s., not significant. Scale bars, 30 µm (**a**, **b**, **d**) and 100 µm (**f**). L, layer.

To examine whether these defects in neuronal differentiation have lasting consequences for cortical development, we generated *Bmal1* knockout (KO) mice by globally deleting exons 6–8 of *Bmal1*, thereby disrupting the core circadian clock machinery^28^ (Extended Data Fig. 5a). In the liver of *Bmal1* KO mice, *Bmal1* transcripts containing exons 6–8 were undetectable, and the rhythmic expression of the canonical clock-controlled genes *Per2*, *Nr1d2*, and *Dbp* was lost or markedly dampened (Extended Data Fig. 5b, c), confirming disruption of circadian clock function. *Bmal1* KO mice and their WT littermates were obtained from heterozygous (*Bmal1*⁺^/^⁻) parents, which retained circadian rhythms, allowing us to assess the role of the fetal clock without disrupting maternal rhythmicity. *Bmal1* KO mice had fewer CUX1⁺RORβ⁻ neurons (layer 2/3) in the primary somatosensory cortex (S1BF) at P5 than their WT littermates, whereas the numbers of RORβ⁺ (layer 4) and CTIP2⁺ (layers 5 and 6) neurons did not differ significantly (Fig. 4f, g). These results indicate that the fetal circadian clock is required for the proper production of layer 2/3 neurons, which are generated during late gestation.

### Maternal circadian rhythm disruption reduces layer 2/3 neurons in the offspring

Despite the essential role of the intrinsic circadian clock, the fetus is continuously exposed to rhythmic cues from the maternal environment^29,30^, raising the possibility that maternal circadian rhythms influence fetal cortical development. To test this, we established a maternal chronodisruption (MCD) model, in which pregnant mice were either maintained under a conventional 12 h light:12 h dark cycle or subjected to repeated phase shifts every two days from E0 until delivery (Fig. 5a). Pups born to MCD dams phenocopied *Bmal1* KO mice: they had fewer CUX1⁺RORβ⁻ neurons (layer 2/3) in S1BF at P5, whereas RORβ⁺ (layer 4) and CTIP2⁺ (layers 5 and 6) neurons did not differ significantly (Fig. 5b, c). These results suggest that maternal circadian rhythms during gestation are important for the proper production of layer 2/3 neurons in the offspring.

**Fig. 5.**
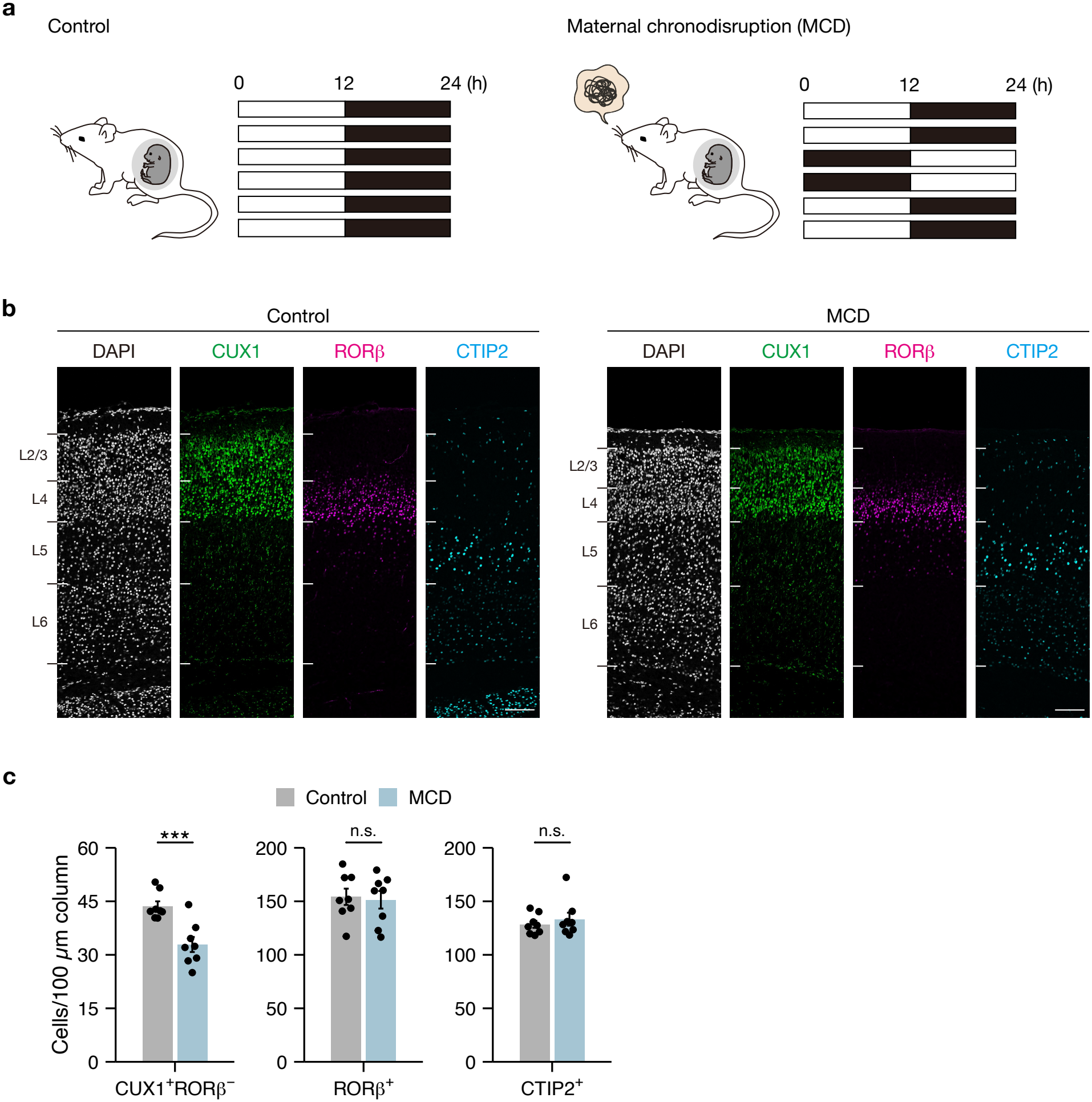
Maternal chronodisruption reduces layer 2/3 neurons in the offspring. **a**, Light schedules. Pregnant mice were maintained under a 12-h light:12-h dark cycle (control) or subjected to a 12-h reversal of the light–dark cycle every 2 days from E0 until delivery (maternal chronodisruption, MCD). White and black bars denote the light and dark phases on consecutive days. **b**, Representative coronal sections of the barrel field of the primary somatosensory cortex (S1BF) of control and MCD offspring at postnatal day 5 (P5), stained for CUX1 (green), RORβ (magenta), CTIP2 (cyan) and DAPI (gray). Ticks mark the layer boundaries. **c**, Numbers of CUX1⁺RORβ⁻, RORβ⁺ and CTIP2⁺ cells over layers 2–6, per 100-µm-wide cortical column. *n* = 8 pups per group from 3 dams each. Bars show mean ± s.e.m., and dots show individual pups. Two-tailed Student’s t-test on pup means; \*\*\**P* < 0.001; n.s., not significant. Scale bar, 100 µm. L, layer.

## Discussion

The central advance of this study is the demonstration that not only clock gene expression but also neuronal differentiation itself exhibits a daily rhythm in the late embryonic stages of the developing neocortex. Transcriptomic profiling of cortical progenitors revealed that their cycling genes segregate into two antiphasic modules: a daytime module enriched for neuronal differentiation genes and a nighttime module enriched for cell-cycle and progenitor-maintenance genes. By fate-mapping progenitor cells *in vivo*, we found that they are more likely to adopt a neuronal fate during the day than at night, matching the phase of the differentiation module. Circadian control of tissue stem cells, in the adult brain and in other tissues alike, has been studied predominantly at the level of proliferation^31–34^. Our results provide the first direct evidence that tissue stem-progenitor cells undergo differentiation rhythmically *in vivo*. They are also the first evidence that a developmental event is gated by circadian time. Although the nighttime module was enriched for cell-cycle genes, the proportion of proliferating progenitors varied only modestly across the day, and clock disruption did not alter progenitor proliferation. The circadian clock therefore appears to have little influence on the size of the proliferating progenitor pool. The nighttime enrichment of cell-cycle transcripts may instead reflect a daily alternation in the transcriptional state of progenitors, between a proliferation-associated state at night and a differentiation-primed state during the day.

Perturbing the clock in several independent ways led to a consistent phenotype. Acute, progenitor-restricted knockdown of *Bmal1*, *Clock*, or *Nr1d2*, clock-disrupting overexpression of BMAL1 with CLOCK, and *Bmal1* deletion each reduced neuronal output during late neurogenesis, when layer 2/3 neurons are generated. Because both reducing the level of a clock component and forcing its arrhythmic overexpression resulted in the same outcome, the critical factor is probably the integrity of the circadian oscillation itself, rather than the level of any individual clock protein.

Are the daily rhythms of fetal progenitors generated intrinsically or imposed by the maternal environment? Our data suggest both. By E16, cortical cells acquire the capacity for cell-intrinsic oscillation, as shown by PER2::LUC rhythms in isolated cells, indicating that the clock operates within progenitors themselves. This is further supported by our finding that BMAL1 binds the promoters of core clock genes such as *Per* and *Cry* in a time-of-day-dependent manner, suggesting that the oscillator drives rhythmic transcription within these cells. At the same time, the fetus develops within a maternal rhythmic environment, and maternal signals that cross the placenta, including glucocorticoids, melatonin and body temperature, have been proposed to entrain fetal clocks^30,35,36^. Our finding that maternal chronodisruption reduces the production of layer 2/3 neurons shows that this external timing also matters. We therefore propose that an intrinsic progenitor clock is entrained and stabilized by maternal cues *in utero*.

Why should fetal neurogenesis be gated by circadian time at all? The circadian clock is fundamentally a mechanism for anticipating the predictable daily changes of the external environment—and for the fetus, that environment is the mother. One possibility is that an intrinsic clock allows fetal progenitors to anticipate the daily rhythms of nutrients and metabolites that reach the fetus, which can influence progenitor fate^37,38^, and to time their behavior accordingly. Whether the daily timing of fetal neuronal differentiation is coordinated with any systemic maternal rhythmic cues remains an open question.

Pregnancy is often accompanied by circadian challenges—shift work, light at night, transmeridian travel—and maternal circadian disruption has been linked to a range of adverse outcomes in offspring, from autism-like alterations in the brain to metabolic, cardiovascular, and immune dysfunction^39–43^. How such disruption affects developing tissues at the cellular level and causes long-lasting adverse outcomes, however, has remained unclear. We found that disrupting maternal rhythms alone perturbs fetal neocortical development, reducing the production of layer 2/3 neurons. Notably, these neurons are a major source of cortico-cortical projections—circuitry strongly implicated in psychiatric and neurodevelopmental disorders^44–46^. Our finding thus offers a possible developmental mechanism underlying these offspring phenotypes associated with neurodevelopmental diseases.

Taken together, our findings reframe the circadian clock as a key regulator of organogenesis rather than solely a homeostatic system of mature tissues. The fetal clock adds a daily rhythm to an otherwise continuous developmental process. Long before it can see the light of day, the fetus has begun to keep a daily time of its own—and to build its body by the clock it keeps.

## Materials and Methods

### Ethics statement

All animal procedures were approved by the Animal Care and Use Committee of The University of Tokyo and the Animal Experiments Committees of Nagoya University. All procedures were performed in accordance with the institutional guidelines for the care and use of laboratory animals.

### Animals

Slc:ICR (ICR) and C57BL/6JJcl (B6J) mice were obtained from Japan SLC and CLEA Japan. PER2::LUC knock-in mice^27^ were obtained from Dr. Joseph Takahashi (University of Texas Southwestern). *Bmal1* KO mice were generated on the ICR strain background by the i-GONAD method as described below. All mice were maintained in a temperature- and relative humidity-controlled (23 ± 3°C and 50 ± 15%, respectively) environment with a normal 12-h light/dark cycle. They were housed two to six per sterile cage (Innocage, Innovive) with chips (PALSOFT, Oriental Yeast), and with irradiated food (CE-2, CLEA Japan) and filtered water available ad libitum.

### Plasmid constructs

EGFP sequence was inserted into the pCAGEN vector to generate pCAGEN-EGFP. To monitor the onset of neuronal differentiation, the *luc2* coding sequence of pGL4.10[luc2] (Promega) was replaced with that of mScarlet3^47^, and a 2.2-kb fragment of the mouse *Neurod1* promoter (chr2:79,456,632–79,458,823, GRCm38/mm10; corresponding to −2,187 to +4 relative to the transcription start site of NM_010894) was inserted upstream, generating pGL4-pNeurod1-mScarlet3. The *Bmal1* and *Clock* cDNAs were cloned from mouse brain extracts and were inserted into pCAGEN to generate pCAGEN-Bmal1 and pCAGEN-Clock, respectively. For construction of shRNA vectors, oligonucleotides corresponding to the target coding sequence and the complementary sequence were inserted into the pSUPER vector (Oligoengine). The targeting sequences were as follows:

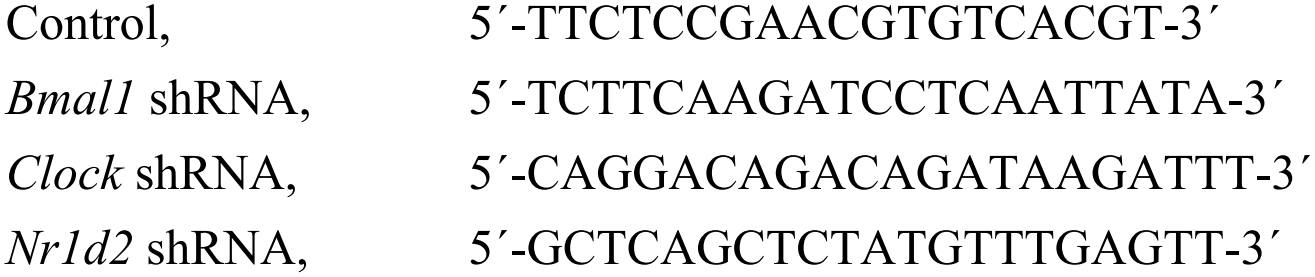

### Tissue preparation

For *in situ* hybridization and immunohistochemistry, mice were transcardially perfused with ice-cold 4% paraformaldehyde (PFA) (Sigma-Aldrich, Electron Microscopy Sciences) in PBS. Brains were isolated, post-fixed at 4°C for variable periods (overnight for *in situ* hybridization and 90–120 min for immunohistochemistry), and then transferred with 30% (w/v) sucrose in PBS, before being embedded in OCT compound (Tissue TEK) and frozen. Coronal sections were sliced at 16 µm thickness for *in situ* hybridization and 12 µm thickness for immunohistochemistry using a cryostat.

### In situ hybridization

RNAscope Multiplex Fluorescent Reagent Kit V2 (ACD) was used following the manufacturer’s instructions. In brief, OCT compound-embedded 16-µm sections were post-fixed with 4% PFA, treated with hydrogen peroxide, and dried at 60°C. After boiled in Target retrieval, sections were dehydrated in ethanol and treated with protease at 40°C for 10 min followed by the target probes (Mm-Arntl-C2 (Bmal1), ACD Cat#438741-C2; Mm-Per2-C1, ACD Cat#454521) at 40°C for 2 hours in a hybridization oven. Signal amplification was reached using amplifiers and label probes (TSA Plus Fluorescein and TSA Plus Cyanine 3 System, AKOYA BIOSCIENCES).

Sections were incubated with DAPI and mounted in Mowiol (Calbiochem). Images were obtained with a laser confocal microscope (Zeiss LSM 880) and were processed with ZEN (Zeiss) and Fiji (U.S. National Institutes of Health) software.

### Single-cell data analysis

The processed single-cell RNA-seq atlas of the developing mouse brain (292,495 cells)^26^ was obtained, together with the authors’ cell annotations, from github.com/linnarsson-lab/development-mouse (raw data, BioProject PRJNA637987). Cells annotated as radial glia, neuroblast or neuron (Class), belonging to dorsal-telencephalic subclasses (cortical/hippocampal glutamatergic, dorsal forebrain, forebrain glutamatergic, neuronal intermediate progenitor, forebrain, Cajal–Retzius, cortical hem and anteromedial cerebral pole) and sampled from the Forebrain, ForebrainDorsal, ForebrainVentral or ForebrainVentroLateral dissections (Tissue) were retained, yielding a neocortical dorsal lineage of 64,428 cells (31,572 neurons, 18,578 radial glia, 14,278 neuroblasts). Cells of the radial glia class are referred to as progenitor cells. Counts were normalized to 10,000 per cell and log-transformed (log(1 + CP10K)), and embryonic ages were rounded to integer days (half-up) to give ten stages (E9–E18). For each cell class and stage, the mean log-normalized expression of 13 core clock genes was calculated, and each gene was z-scored across all class × stage bins; empty bins are shown in gray. Analyses were performed with scanpy v1.12.1^48^ in Python.

### PER2::LUC bioluminescence recording

Pregnant PER2::LUC knock-in mice were killed by cervical dislocation, and embryos were collected in ice-cold PBS. Brains were removed in ice-cold HBSS, and forebrains (E9) or neocortices (E16) were dissected. E9 forebrains were pooled within each litter, whereas E16 neocortices were processed individually. Tissues were dissociated with Neuron Dissociation Solutions (FUJIFILM Wako, 291-78001): they were incubated in 50 µl of enzyme solution at 37 °C for 15 min, pelleted by centrifugation (600g, 2 min, room temperature), triturated 50 times in 50 µl of dispersion solution, and recovered by centrifugation through 50 µl of isolation solution. Cells were resuspended in recording medium (DMEM (Sigma-Aldrich, D2902) supplemented with 2% B27 (Gibco), 10 mM HEPES, 3.5 mg ml⁻¹ D-glucose, 0.38 mg ml⁻¹ sodium bicarbonate, 0.29 mg ml⁻¹ L-glutamine, 100 U ml⁻¹ penicillin, 100 µg ml⁻¹ streptomycin and 0.2 mM D-luciferin (Gold Biotechnology, LUCK-1G); pH 7.2) containing 20 ng ml⁻¹ bFGF, and seeded into uncoated white 96-well plates at a final density of 3 × 10⁵ cells ml⁻¹ (200 µl per well).

Bioluminescence was measured at 35 °C with a plate luminometer (Churitsu Electric, CL96A-4IC), with a 6-s integration per well every 10 min. For detrending, a 24-h centered moving average was subtracted from each trace, and the residuals were smoothed with a 2-h moving average. Mean traces and s.e.m. were calculated in R.

### Flow cytometry

The neocortices were dissected and dissociated with Neuron Dissociation Solutions (FUJIFILM Wako, 291-78001). Dissociated cells were incubated for 15 min on ice in 0.5% bovine serum albumin (BSA)/HBSS with antibodies. Cells were sorted on FACSAria IIIu (BD Biosciences) or Cell Sorter MA900 (Sony). Debris and aggregated cells were removed by gating on the basis of forward and side scatter. Among the cells negative for the endothelial marker Isolectin B4^49^, progenitor cells were defined as cells positive for the progenitor marker CD133 (also known as prominin)^50^ and negative for the neuronal marker CD24^51^, whereas differentiating neurons were defined as cells negative for CD133 and positive for CD24. Antibodies used were as follows:

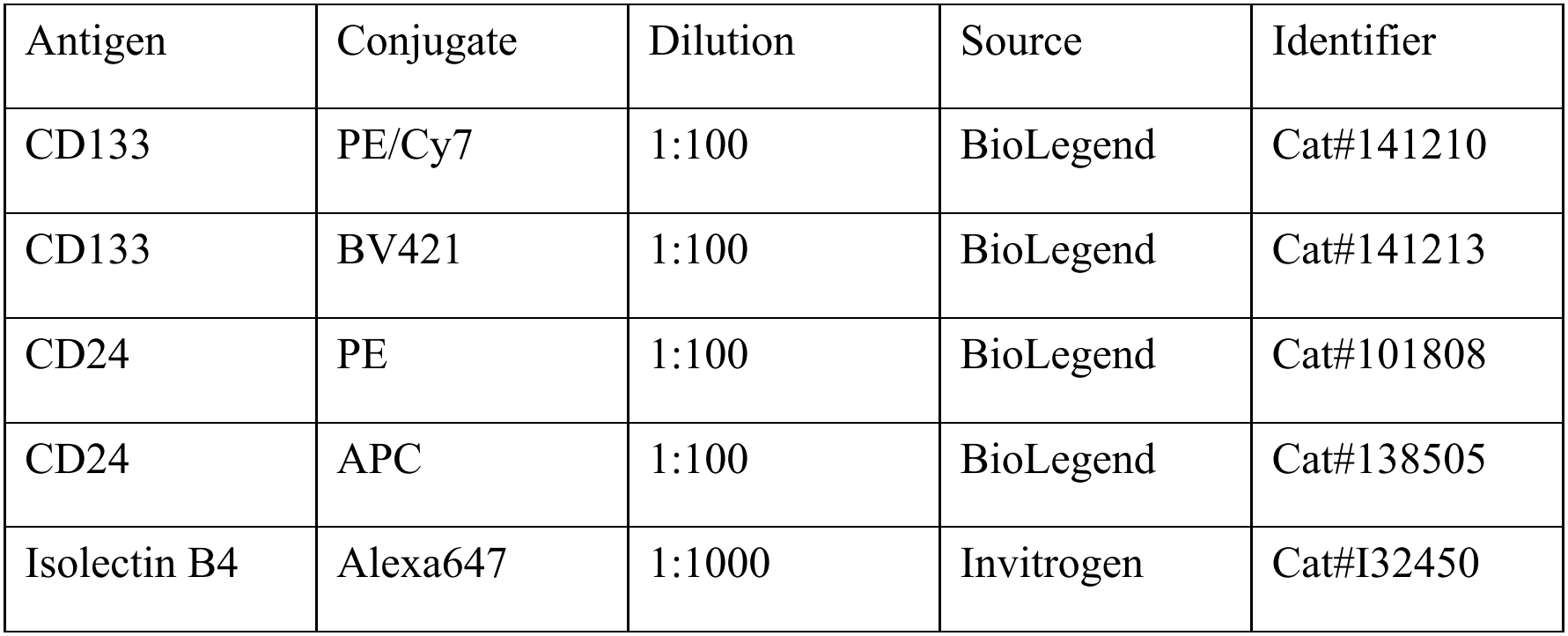

### RNA-sequencing analysis

For the time-series RNA-sequencing of progenitor cells and differentiating neurons (Fig. 1, Fig. 2 and Extended Data Fig. 2), 50,000 cells of each population were collected by FACS from individual embryos, with three to four embryos analyzed per time point, and total RNA was isolated using RNAiso Plus (Takara). Approximately 20 ng of total RNA was used for cDNA amplification (9 PCR cycles) with the NEBNext Single Cell/Low Input RNA Library Prep Kit for Illumina (E6420, NEB). For the RNA-sequencing of electroporated progenitor cells (Extended Data Fig. 4), 2,000 GFP⁺CD133⁺CD24⁻ cells were sorted directly into lysis buffer from individual embryos (three embryos per condition and time point), and full-length cDNA was generated following the FLASH-seq protocol^52,53^ with 10 PCR cycles. In both cases, sequencing libraries were prepared from the amplified cDNA with NEBNext Ultra II FS reagents and NEBNext Multiplex Oligos for Illumina (NEB), and sequenced on a NextSeq 2000 (Illumina) with 36-bp paired-end reads. Reads were aligned to the mouse reference genome (GRCm38/mm10, UCSC iGenomes) with STAR v2.7.10a^54^. Reads overlapping exons were counted per gene with featureCounts (Subread v2.0.1;^55^) using the UCSC mm10 gene annotation, and transcripts per million (TPM) were calculated. For the time-series RNA-sequencing, genes with a read count of at least one in all samples were defined as expressed genes and used for subsequent analysis; for the electroporation experiment, all 24,421 annotated genes were analyzed. Gene ontology (GO) enrichment analysis of the day and night genes (Fig. 2d, e) was performed with g:Profiler^56^ for biological process terms, using the 13,085 genes expressed in progenitor cells as the background and the g:SCS method for multiple-testing correction.

### MetaCycle analysis

Circadian cycling genes were determined using MetaCycle^57^ with the following options: cycMethod = c(“JTK”, “LS”), minper = 20, maxper = 28. Genes were considered cycling at BH.Q < 0.01 and rAMP > 0.1 for the time-series RNA-sequencing of cortical progenitor cells and differentiating neurons (Fig. 1d, Fig. 2, and Extended Data Fig. 2), and at meta2d *P* < 0.05 without multiple-testing correction for the BMAL1+CLOCK overexpression experiment (Extended Data Fig. 4). The same analysis was applied to the proportion of Ki67⁺ cells per animal (Fig. 3i), which gave meta2d P = 1.3 × 10⁻³ with rAMP = 0.065 and therefore did not meet the rAMP > 0.1 criterion. Heatmaps were created by averaging replicates by time-point. For clustering, time-point-averaged expression values of cycling genes were z-scored for each gene and subjected to hierarchical clustering based on Euclidean distance with Ward’s method (ward.D2; hclust in R), and the resulting dendrogram was cut into two clusters.

### CUT&RUN

For CUT&RUN, the neocortices of multiple embryos from one dam were pooled for each time point (ZT0, ZT4, ZT8, ZT12, ZT16 and ZT20 on E15 and E16). Cells were dissociated and stained with BV421-conjugated anti-CD133 and APC-conjugated anti-CD24 antibodies as described above, and progenitor cells (CD133⁺CD24⁻) were isolated with a Cell Sorter MA900 (Sony). For each time point, 200,000 sorted cells were cross-linked with 0.5 mg ml⁻¹ DSP (Thermo Fisher Scientific) for 30 min at room temperature, quenched with 100 mM Tris-HCl (pH 7.5), resuspended in BAMBANKER (GC Lymphotec) and stored at −80 °C.

Spike-in CUT&RUN was performed as described^58,59^ with modifications. Thawed cells were bound to 20 µl of concanavalin A-coated magnetic beads (Bangs Laboratories) and incubated overnight at 4 °C with 1 µl of anti-BMAL1 antibody (Cell Signaling Technology, #14020). Beads were then incubated with pAG-MNase for 1–4 h at 4 °C, and digestion was stopped with an equal volume of 2× stop buffer containing 0.5 ng ml⁻¹ *Drosophila melanogaster* genomic DNA as a spike-in. Released fragments were size-selected with Sera-Mag beads (Cytiva). The antibody used was as follows:

| Antigen | Host | Amount | Source | Identifier |
|---|---|---|---|---|
| BMAL1 | Rabbit | 1 µl/assay | Cell Signaling Technology | Cat#14020 |

Sequencing libraries were prepared with the NEBNext Ultra II DNA Library Prep Kit for Illumina (NEB, #E7645) and sequenced on a NextSeq 2000 (Illumina) with 36-base paired-end reads.

Sequencing reads were aligned to a combined mouse (GRCm38/mm10) and *Drosophila melanogaster* (dm6) reference with Bowtie 2 v2.3.5.1^60^ and sorted with Samtools v1.10^61^. PCR duplicates were removed with Picard MarkDuplicates v2.26.10, reads overlapping ENCODE mm10 blacklist regions were discarded with BEDTools^62^, and the remaining alignments were split into mouse and *Drosophila* reads. To correct for differences in recovery between samples, the mouse reads of each sample were randomly downsampled by the ratio of the lowest *Drosophila* spike-in read count across samples to the spike-in read count of that sample (samtools view -s). Spike-in-normalized alignments were converted to bigWig files with bamCoverage from deepTools^63^, with reads extended to 250 bp and a bin size of 10 bp; for display, bigWig files with a bin size of 50 bp and a smoothing window of 200 bp were used. Genome-browser tracks around clock gene promoters (Extended Data Fig. 3b) were generated with pyGenomeTracks^64^ using UCSC mm10 ncbiRefSeq gene models; for each gene, the displayed window was centered on the annotated transcription start site closest to the signal summit (±5 kb).

### *In utero* electroporation

The introduction of plasmid DNA into progenitor cells in the embryonic brain was performed as previously described^65^. In brief, plasmid DNA was injected into the lateral ventricle with an injector (FemtoJet, Eppendorf), electrodes were positioned at the flanking ventricular regions, and four pulses of 33 V for 50 ms were applied at intervals of 950 ms using an electroporator (CUY21, NEPA GENE). The uterine horn was returned to the abdominal cavity so that the embryos continued to develop. The pCAGEN-EGFP plasmid was used to identify successfully electroporated cells. Plasmids were injected at the following final concentrations: pCAGEN-EGFP, 1 µg µl⁻¹; pGL4-pNeurod1-mScarlet3, 4 µg µl⁻¹ (Fig. 3a–c); shRNA vectors, 4 µg µl⁻¹ (Fig. 4a–c); and pCAGEN-Bmal1 and pCAGEN-Clock, 1 µg µl⁻¹ each, or empty pCAGEN at 2 µg µl⁻¹ (Fig. 4d, e and Extended Data Fig. 4).

### FlashTag (FT)

Isochronic cohorts of progenitor cells were labeled by FlashTag as described^66,67^, with modifications. 1 mM carboxyfluorescein succinimidyl ester (CFSE; Cellstain-CFSE, Dojindo, C375) in PBS was injected into the lateral ventricle of embryos at E15 and E16 at either ZT0 or ZT12, labeling progenitors in M phase at the ventricular surface at the time of injection. Embryos were collected 10 h later, and labeled cells were detected with an anti-fluorescein antibody.

### Immunohistofluorescence analysis

Except for the sections shown in Fig. 3b and Fig. 4b, d, coronal sections were first subjected to antigen retrieval in Target Retrieval Solution (Dako, S1699) at 105 °C for 10 min in an autoclave. Sections were then exposed to Tris-buffered saline containing 0.1% Triton X-100 and 3% bovine serum albumin (blocking solution) for 60–120 min at room temperature, incubated overnight at 4°C with primary antibodies in blocking solution and for 60–120 min at room temperature with Alexa Fluor-conjugated secondary antibodies and DAPI (1:1000, Dojindo) or Hoechst 33342 (1:2000, Invitrogen, H3570) in blocking solution, and finally mounted in Mowiol (Calbiochem). Images were obtained with a laser confocal microscope (Zeiss LSM 880 or Zeiss LSM 980) and were processed with ZEN (Zeiss) and Fiji (U.S. National Institutes of Health) software. In some analyses, nuclei were segmented with Cellpose-SAM (cellpose v4.0.6;^68^. Antibodies used were as follows:

Primary antibodies

| Antigen | Host | Dilution | Source | Identifier |
|---|---|---|---|---|
| Fluorescein (CFSE) | Goat | 1:1000 | Novus Biologicals | Cat#NB600-493 |
| CUX1 | Rabbit | 1:500 | Proteintech | Cat#11733-1-AP |
| CTIP2 | Rat | 1:1000 | Abcam | Cat#ab18465 |
| DCX | Rabbit | 1:500 | Abcam | Cat#ab18723 |
| GFP | Mouse | 1:200 | Santa Cruz | Cat#sc-9996 |
| GFP | Rabbit | 1:2000 | MBL | Cat#598 |
| GFP | Rat | 1:1000 | Nacalai | Cat#04404-84 |
| Ki67 | Rat | 1:500 | Thermo Fisher Scientific | Cat#14-5698-82 |
| NeuroD1 | Rabbit | 1:1000 | Selleck | Cat#F1690 |
| RFP (mCherry) | Goat | 1:1000 | Sicgen | Cat#AB0040-200 |
| RORβ | Mouse | 1:500 | Perseus Proteomics | Cat#PP-N7927-00 |
| SOX2 | Rabbit | 1:200 | Cell Signaling Technology | Cat#3728S |

Secondary antibodies (all raised in donkey)

| Target species | Conjugate | Dilution | Source | Identifier |
|---|---|---|---|---|
| Goat | Alexa Fluor 488 | 1:1000 | Invitrogen | Cat#A11055 |
| Goat | Alexa Fluor 555 | 1:1000 | Invitrogen | Cat#A21432 |
| Mouse | Alexa Fluor 488 | 1:1000 | Invitrogen | Cat#A21202 |
| Mouse | Alexa Fluor 647 | 1:1000 | Invitrogen | Cat#A78947 |
| Rabbit | Alexa Fluor 488 | 1:1000 | Invitrogen | Cat#A21206 |
| Rabbit | Alexa Fluor 555 | 1:1000 | Invitrogen | Cat#A31572 |
| Rabbit | Alexa Fluor 647 | 1:1000 | Invitrogen | Cat#A31573 |
| Rat | Alexa Fluor 488 | 1:1000 | Invitrogen | Cat#A21208 |
| Rat | Alexa Fluor 555 | 1:1000 | Invitrogen | Cat#A78945 |

### Generation of *Bmal1* KO mice

*Bmal1* knockout mice were generated on the ICR background by i-GONAD as previously reported^69^. Two CRISPR RNAs (crRNAs; Integrated DNA Technologies) targeting the introns flanking exons 6–8 of the mouse *Bmal1* (*Arntl*) locus were annealed with trans-activating crRNA (tracrRNA; Integrated DNA Technologies) at 94 °C for 2 min, then mixed with HiFi Cas9 Nuclease (Integrated DNA Technologies) and a 100-nucleotide single-stranded oligodeoxynucleotide (ssODN) providing 50-nucleotide homology arms to the two cut ends, so that the intervening 1,955-bp region (chr7:112,882,436–112,884,390, GRCm39) encompassing exons 6–8 was deleted. The mixture was injected into the oviduct lumen of pregnant mice at E0.7, followed by electroporation with three 40-V, 5-ms pulses at 50-ms intervals and then three 10-V, 50-ms pulses at 50-ms intervals (CUY21, NEPA GENE). Offspring were genotyped by PCR on genomic DNA from toe biopsies using a three-primer reaction that yields a 269-bp product from the wild-type allele and an 876-bp product from the deleted allele, and the deletion was verified by Sanger sequencing (Eurofins Genomics). The line was subsequently maintained by intercrossing heterozygous (*Bmal1*⁺/⁻) mice. The crRNA target, ssODN and genotyping primer sequences were as follows:

crRNA target 1, 5’-GTCGCACATCTGTATTGACG-3’

crRNA target 2, 5’-ACCTGTAGTCAAGGGCATAT-3’

ssODN, 5’- TAAATGAGAGCCTTCTGTATGATGACAAGTTATGTCGCACATCTGTATTGTGCCCTTGACTACAGGTATGACCACTCTTGCCTACACTGTCCCTGACACA-3’

Genotyping primer 1 (forward), 5’-GGGGATTTCCATCTGTGTTTAC-3’

Genotyping primer 2 (forward), 5’-CCGTGCTAAGGATGGCTGTTCAG-3’

Genotyping primer 3 (reverse), 5’-CTCATCTGCTTATCTGCTCTGGGG-3’

### Quantitative RT-PCR (RT-qPCR) analysis

Total RNA was isolated from livers using RNAiso Plus (Takara). Reverse transcription (RT) was performed with 1 μg of total RNA using ReverTra Ace qPCR Master Mix with gDNA remover (TOYOBO). The resulting cDNA was subjected to real-time polymerase chain reaction (PCR) analysis in LightCycler 96 (Roche) with KAPA SYBR Fast qPCR Kit (NIPPON Genetics). The amount of target mRNA was normalized by that of *Gapdh* mRNA. Primer sequences were as follows:

*Bmal1* (targeting exon 6–8)

Forward: 5’-AAGTATGGACACAGACAAAGAT-3’

Reverse: 5’-CCTCCCTTGCATTCTTGAT-3’

*Dbp*

Forward: 5’-TAATGACCTTTGAACCTGATCCC-3’

Reverse: 5’-TGATTGGTTGAGGCTTCAGT-3’

*Gapdh*

Forward: 5’-ATGAATACGGCTACAGCAACAGG-3’

Reverse: 5’-CTCTTGCTCAGTGTCCTTGCTG-3’

*Nr1d2*

Forward: 5’-AGCTTGAGAAAGATAAACTCCTATT-3’

Reverse: 5’-CGTAAGCAGCAGTTATGGTC-3’

*Per2*

Forward: 5’-ATCCTCTCAGTGTGTTCCCTTA-3’

Reverse: 5’-TAGTCCAGAGCAGGCATTT-3’

## Statistical analysis

Quantitative data are presented as means ± s.e.m.; *n* refers to the number of individual animals (embryos or pups), unless otherwise stated in the figure legends. Two groups were compared with the two-tailed Student’s or Welch’s t-test, and multiple groups by one-way ANOVA followed by Tukey’s or Dunnett’s multiple-comparison test, as indicated in the figure legends. Where individual cortical layers or neuronal subtypes are shown, each was compared separately. *P* < 0.05 was considered statistically significant. Statistical analyses were performed in R and Python (SciPy). The statistical test used and the number of animals in each experiment are stated in the respective figure legends. Test statistics, degrees of freedom and exact P values were as follows. Fig. 3c: F(3, 28) = 63.15, P = 1.4 × 10⁻¹², with Tukey-adjusted P = 5.5 × 10⁻⁹ (E15 day versus E15 night), 2.6 × 10⁻³ (E15 night versus E16 day) and 4.5 × 10⁻⁸ (E16 day versus E16 night). Fig. 3f: F(3, 20) = 9.19, P = 5.0 × 10⁻⁴, with Tukey-adjusted P = 0.021, 6.6 × 10⁻³ and 2.5 × 10⁻³ for the same three comparisons. Fig. 4c: SOX2⁺, F(3, 10) = 9.37, P = 3.0 × 10⁻³, with Dunnett t = 4.37, 4.26 and 3.25 and adjusted P = 3.7 × 10⁻³, 4.4 × 10⁻³ and 0.024 for *Bmal1*, *Clock* and *Nr1d2* shRNA, respectively; DCX⁺, F(3, 10) = 7.17, P = 7.5 × 10⁻³, with t = −3.50, −2.97 and −3.96 and adjusted P = 0.015, 0.037 and 7.4 × 10⁻³; Ki67⁺, F(3, 11) = 0.64, P = 0.60, with t = −0.66, 0.59 and −0.74 and adjusted P = 0.86, 0.89 and 0.82. Fig. 4e: t = 3.16, d.f. = 3.19, P = 0.047. Fig. 4g: t(7) = 3.55, P = 9.3 × 10⁻³ (CUX1⁺RORβ⁻); t(7) = 0.68, P = 0.52 (RORβ⁺); t(7) = −0.46, P = 0.66 (CTIP2⁺). Fig. 5c: t(14) = 4.31, P = 7.2 × 10⁻⁴ (CUX1⁺RORβ⁻); t(14) = 0.25, P = 0.81 (RORβ⁺); t(14) = −0.69, P = 0.50 (CTIP2⁺).

## Data availability

The RNA-sequencing and CUT&RUN data generated in this study have been deposited in the NCBI Gene Expression Omnibus (GEO) under accession codes GSE358743 (RNA-sequencing) and GSE358744 (CUT&RUN). These data will be made publicly available upon publication of this study. The RNA-sequencing series comprises the time-series RNA-sequencing of cortical progenitor cells (43 samples) and differentiating neurons (46 samples) and the RNA-sequencing of electroporated progenitor cells (24 samples), and includes raw read counts and transcripts per million for each experiment, the MetaCycle input and output tables, and the lists of expressed and cycling genes. The CUT&RUN series comprises the BMAL1 CUT&RUN of cortical progenitor cells (12 samples) and includes the spike-in-normalized coverage tracks used for the genome-browser display. All sequencing data were aligned to the mouse mm10 (GRCm38) reference. The single-cell RNA-sequencing atlas of the developing mouse brain reanalyzed in this study is publicly available (BioProject PRJNA637987; processed data and cell annotations at github.com/linnarsson-lab/development-mouse).

## Code availability

Custom R and Python scripts used for the rhythmicity, clustering and genome-browser-track analyses are available from the corresponding author upon request.

## Acknowledgments

We thank the One-Stop Sharing Facility Center for Future Drug Discoveries (The University of Tokyo) for sharing instruments; Y. Kuroda, M. Sekiya, T. Shibasaki, M. Anderson, K. Tabata, M. Okajima and Y. Mitsutomo (The University of Tokyo) and T. Toda (Nagoya University) for technical assistance; and members of the Gotoh laboratory for discussion.

## Funding

This research was supported by the Brain/MINDS 2.0 program of the Japan Agency for Medical Research and Development (AMED) (JP26wm0625223 for Y.G.); the International Research Center for Neurointelligence (WPI-IRCN) at The University of Tokyo Institutes for Advanced Study (UTIAS); KAKENHI grants from the Ministry of Education, Culture, Sports, Science, and Technology of Japan and the Japan Society for the Promotion of Science (JP24K23290 for L.F.; JP24K18214 for T.K.; JP25K18471 for H.S.; JP25H00435, JP24H02322, JP22KK0107, JP25K22503 and JP25K24466 for Y.G.); the Platform for Advanced Genome Science (PAGS) (JP22H04925); the Kurata Grants from the Hitachi Global Foundation (for L.F.); the Asahi Glass Foundation (for M.H.); and the Takeda Science Foundation (for T.H.).

## Author Contributions

L.F.: conception and design, collection and assembly of data, data analysis and interpretation, funding acquisition, and manuscript writing. T.K.: conception and design, data interpretation, funding acquisition, and study supervision. S.K.: collection and assembly of data, and data analysis. H.S.: establishment of the RNA-sequencing and CUT&RUN methods, funding acquisition, and study supervision. T.M., T.H. and M.H.: support for the PER2::LUC bioluminescence experiments. T.H. and M.H.: data interpretation, funding acquisition, and study supervision. Y.G.: conception and design, data interpretation, funding acquisition, administrative support, study supervision, and manuscript writing. All authors: revision and final approval of the manuscript.

## Competing Interests

The authors declare no competing interests.

## Materials & Correspondence

Correspondence and requests for materials should be addressed to Y.G.

---

**Extended Data Fig. 1.**
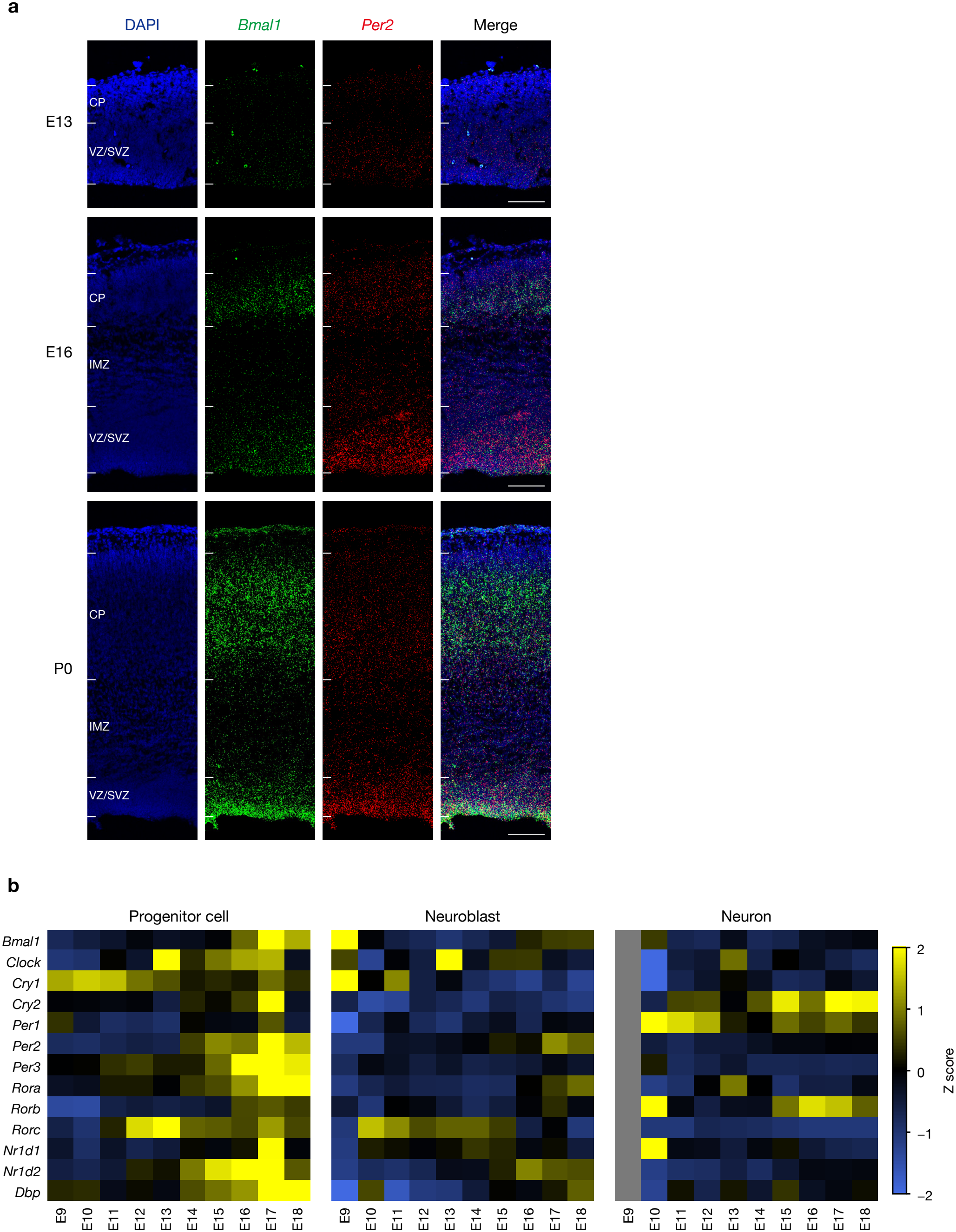
Clock gene expression increases in the neocortex during late gestation. **a**, RNAscope *in situ* hybridization for *Bmal1* (green) and *Per2* (red) in coronal sections of the neocortex at embryonic day (E)13, E16 and postnatal day 0 (P0), with DAPI (blue). Ticks mark the boundaries of the CP, IMZ and VZ/SVZ. **b**, Heatmaps of the expression of 13 core clock genes in progenitor cells, neuroblasts and neurons of the neocortical dorsal lineage from E9 to E18, reanalyzed from a single-cell RNA-sequencing atlas of the developing mouse brain^26^. Mean log-normalized expression was calculated for each cell class and stage and z-scored for each gene across all bins; the color scale is capped at ±2. Gray denotes a bin with no cells (neurons at E9). Bins contained 15–7,392 cells (64,428 cells in total); the bins for neuroblasts at E9 (15 cells) and neurons at E10 (55 cells) contained fewer than 100 cells. Scale bars, 100 µm. CP, cortical plate; IMZ, intermediate zone; VZ, ventricular zone; SVZ, subventricular zone.

**Extended Data Fig. 2.**
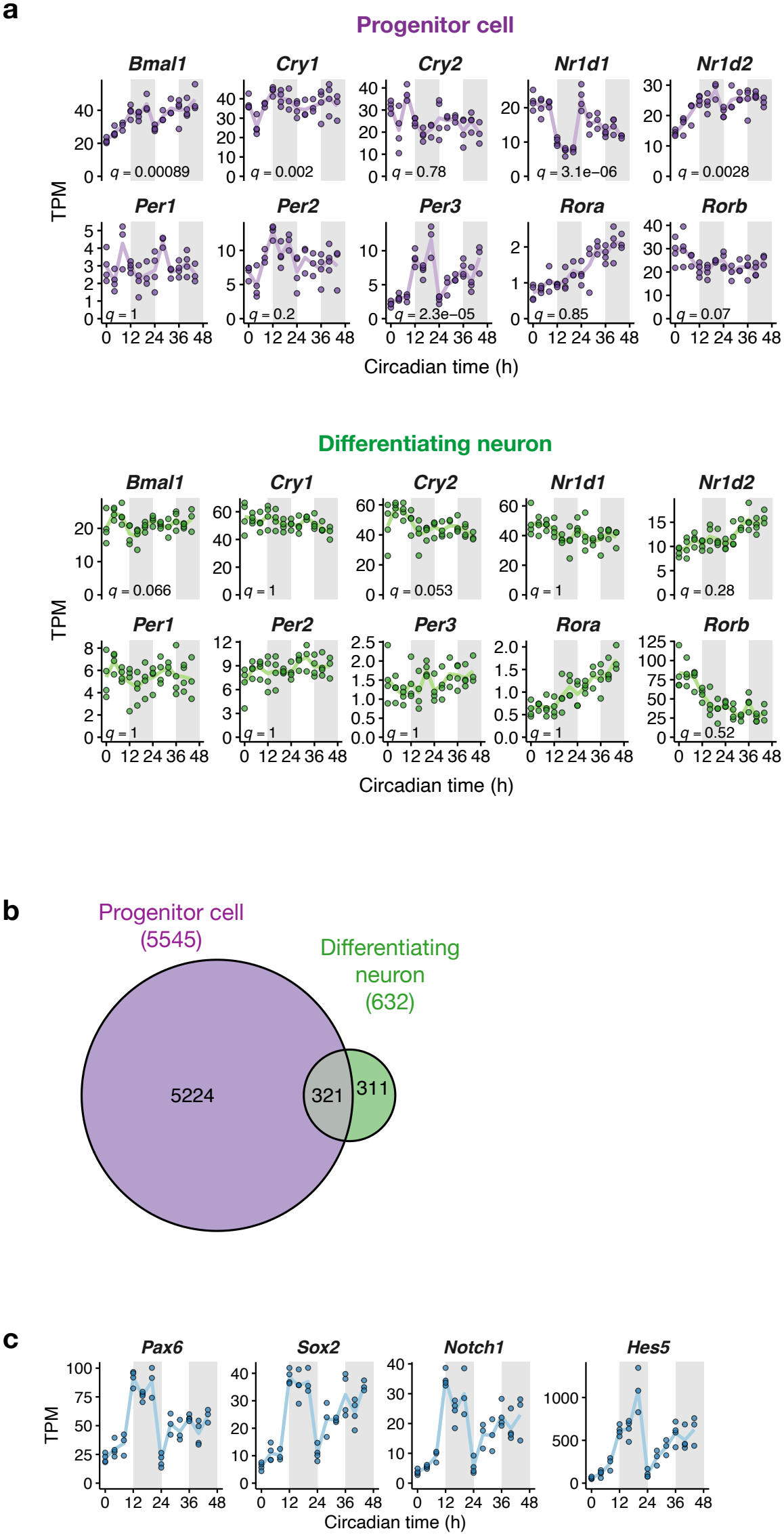
Cortical progenitors show stronger circadian gene expression than differentiating neurons. **a**, Expression of core clock genes in progenitor cells (top, purple) and differentiating neurons (bottom, green) from the time-series RNA sequencing in Fig. 1c. Dots, individual embryos; lines, mean of each time point. *q* values are Benjamini–Hochberg-adjusted *P* values from MetaCycle. Gray shading denotes subjective night. **b**, Venn diagram of cycling genes identified in progenitor cells (5,545 genes) and differentiating neurons (632 genes) with MetaCycle (Benjamini–Hochberg-adjusted *q* < 0.01, relative amplitude > 0.1); 321 genes cycled in both populations. **c**, Expression of the progenitor genes *Pax6*, *Sox2*, *Notch1* and *Hes5*, which were classified as night genes, in progenitor cells. Dots, individual embryos; lines, mean of each time point. Gray shading denotes subjective night. *n* = 3–4 embryos per time point for each population (43 progenitor and 46 neuron samples in total). TPM, transcripts per million.

**Extended Data Fig. 3.**
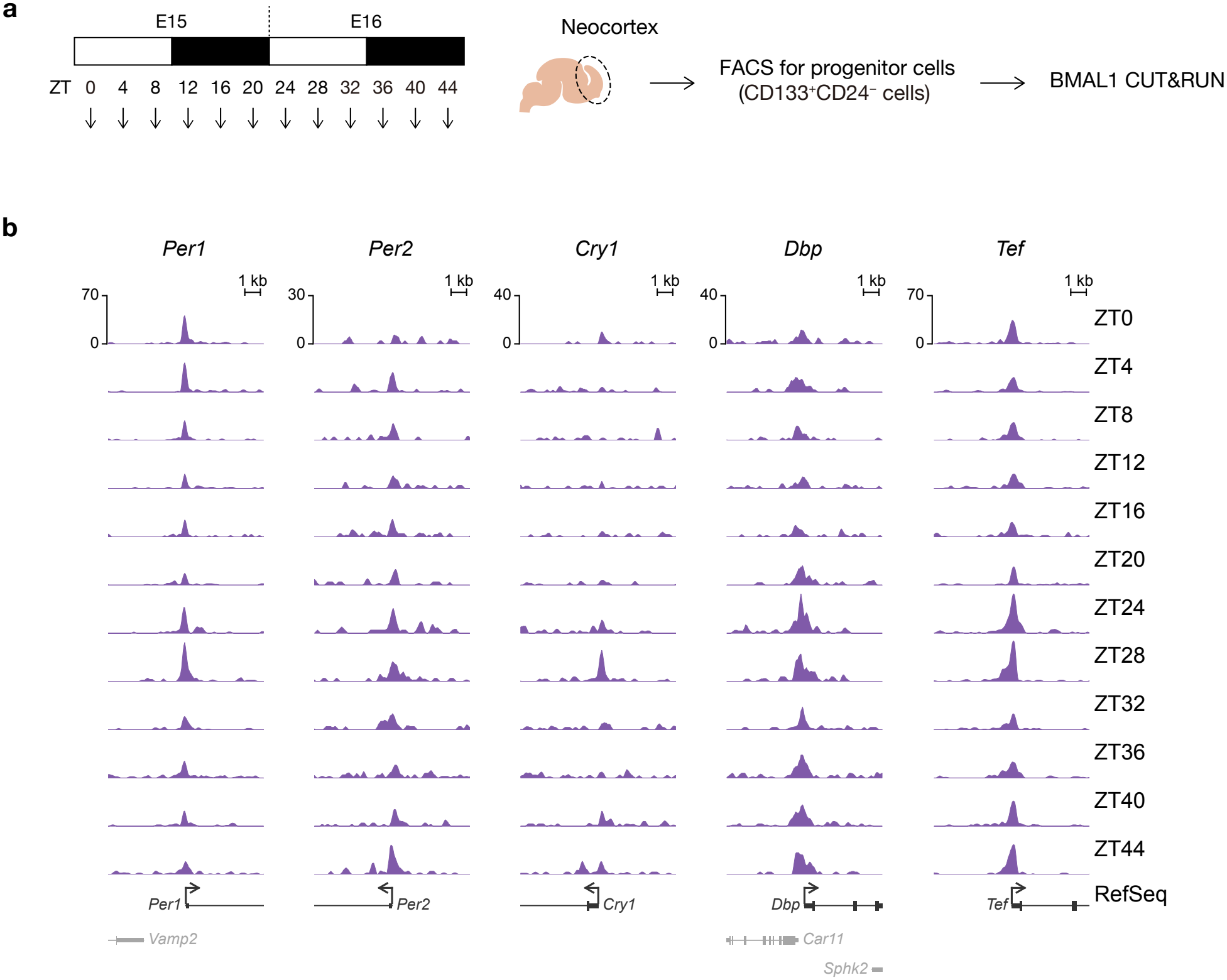
BMAL1 occupancy at clock target genes varies with time of day in cortical progenitors. **a**, Design of the BMAL1 CUT&RUN time course. Progenitor cells (CD133⁺CD24⁻) were isolated by fluorescence-activated cell sorting (FACS) from the neocortex every 4 h from ZT0 to ZT44 over E15 and E16 and subjected to CUT&RUN for BMAL1. White and black bars denote the light and dark phases. **b**, Genome-browser tracks of spike-in-normalized BMAL1 CUT&RUN signal at *Per1*, *Per2*, *Cry1*, *Dbp* and *Tef*. Each 10-kb window is centered on the transcription start site (arrow) closest to the signal summit; RefSeq gene models are shown below, with neighboring genes in gray. For each gene, the y-axis range is the same at all time points. *n* = 1 sample per time point, pooled from multiple embryos. Scale bars, 1 kb. ZT, zeitgeber time.

**Extended Data Fig. 4.**
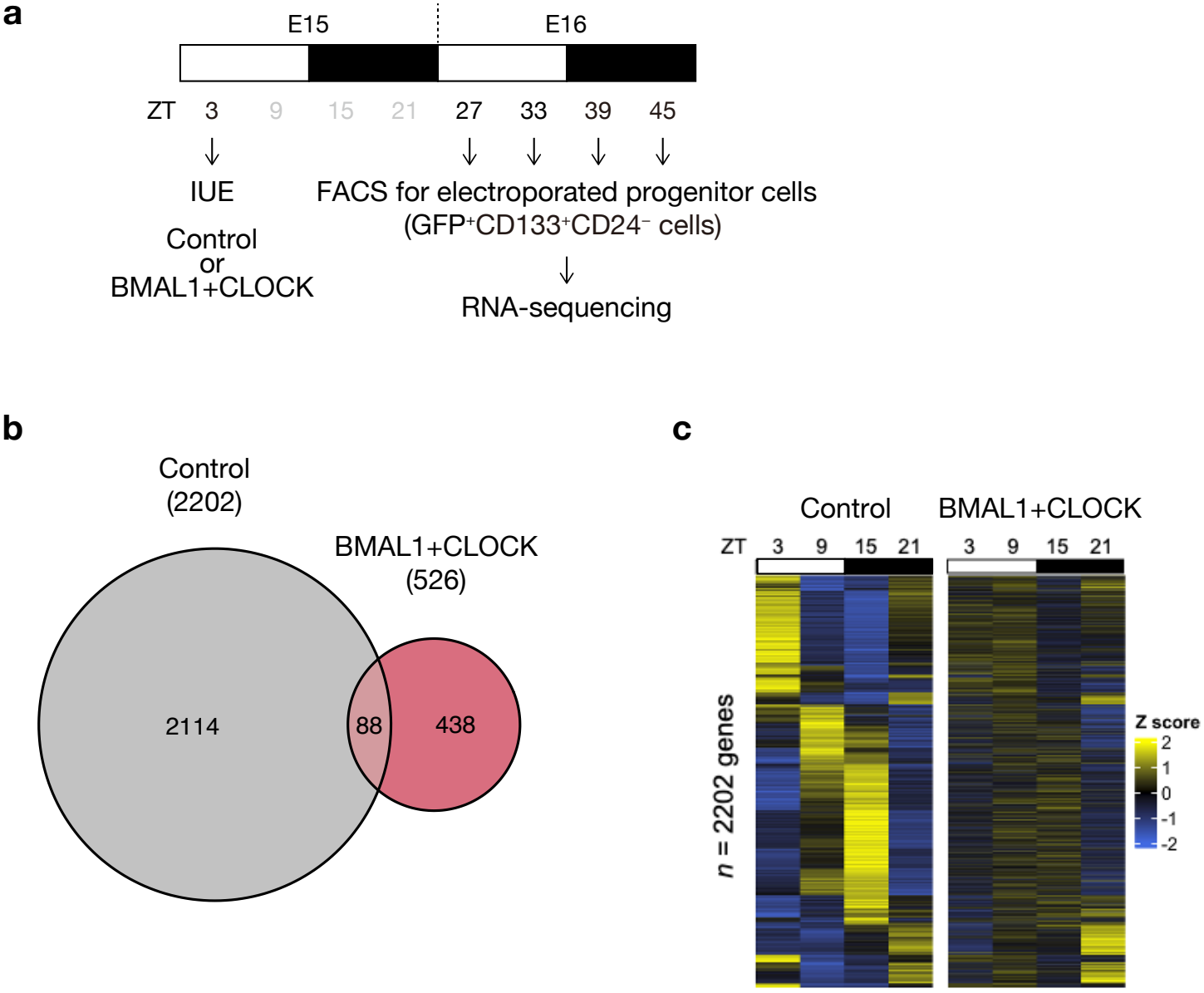
BMAL1+CLOCK overexpression dampens rhythmic gene expression in cortical progenitors. **a**, Design of the time-series RNA sequencing after BMAL1+CLOCK overexpression. pCAGEN-EGFP was co-electroporated *in utero* with empty pCAGEN (control) or with pCAGEN-Bmal1 and pCAGEN-Clock (BMAL1+CLOCK) at ZT3 on E15, and electroporated progenitor cells (GFP⁺CD133⁺CD24⁻) were isolated by fluorescence-activated cell sorting (FACS) at ZT27, ZT33, ZT39 and ZT45 on E16 and subjected to RNA sequencing. White and black bars denote the light and dark phases. **b**, Venn diagram of cycling genes in control (2,202 genes) and BMAL1+CLOCK (526 genes) progenitor cells, defined by MetaCycle *P* < 0.05 without multiple-testing correction; 88 genes cycled in both conditions. **c**, Heatmaps of the 2,202 genes cycling in control cells. Expression was averaged for each time point and z-scored for each gene across both conditions, and genes were ordered by peak phase in control cells. *n* = 3 embryos per condition and time point. IUE, *in utero* electroporation; ZT, zeitgeber time.

**Extended Data Fig. 5.**
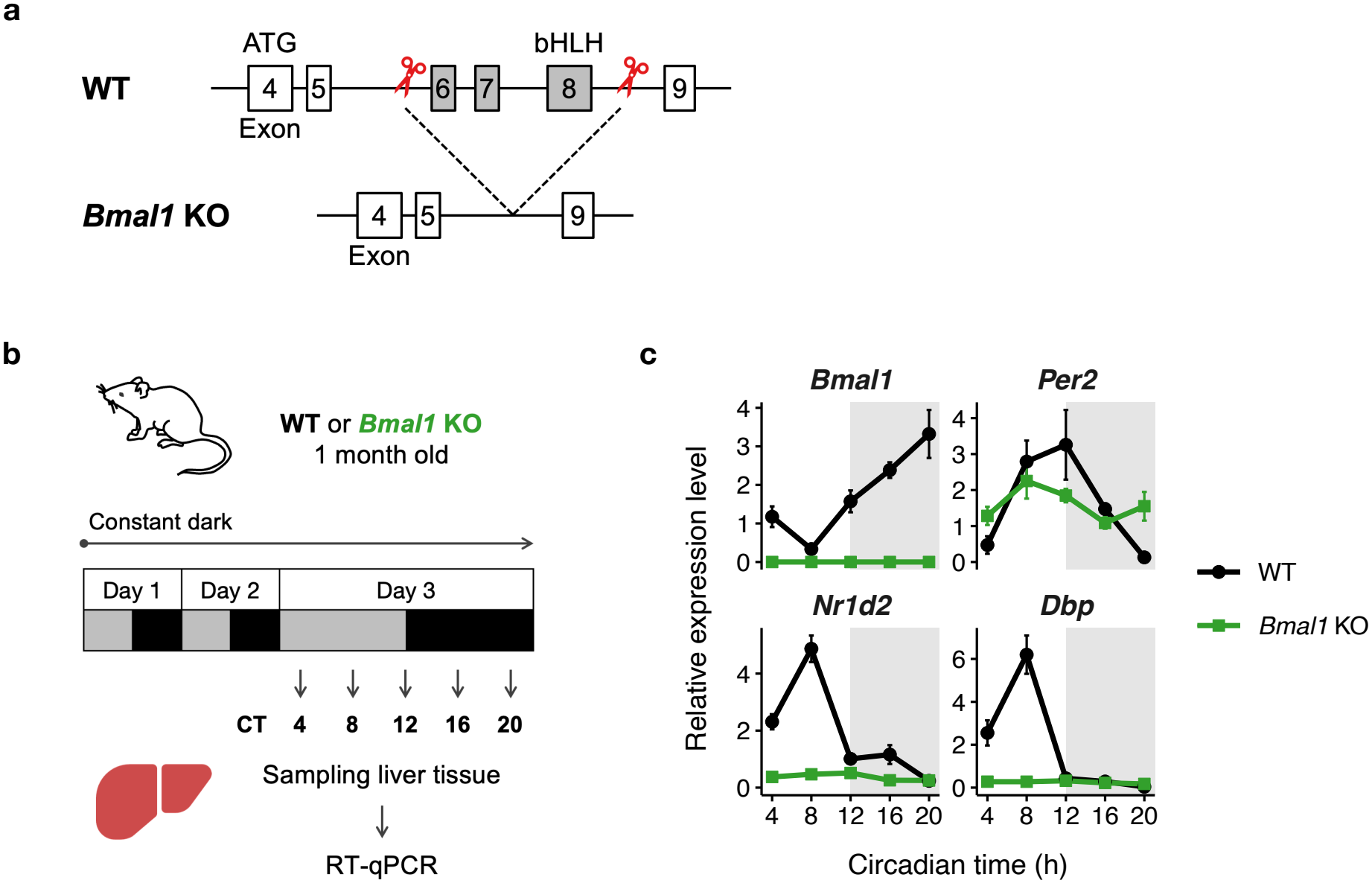
*Bmal1* knockout disrupts rhythmic clock gene expression. **a**, Strategy for generating *Bmal1* knockout (KO) mice. Exons 6–8 (gray) were deleted by i-GONAD with two crRNAs targeting the flanking introns (scissors). **b**, Sampling schedule. One-month-old wild-type (WT) and *Bmal1* KO mice were kept in constant darkness, and livers were collected every 4 h from CT4 to CT20 on day 3 and analyzed by RT-qPCR. Gray and black bars denote subjective day and subjective night, respectively. **c**, Expression of *Bmal1*, *Per2*, *Nr1d2* and *Dbp* in the liver, normalized to *Gapdh*. The *Bmal1* primers target exons 6–8. Gray shading denotes subjective night. Points and error bars show mean ± s.e.m.; *n* = 3 mice per genotype and time point. bHLH, basic helix–loop–helix; CT, circadian time; RT-qPCR, quantitative reverse-transcription PCR.

## Notes

### Competing Interest Statement

The authors have declared no competing interest.

